# Programmable 4D Bioprinted Constructs with Controllable Transformations via Gradient Residual Stress Modulation

**DOI:** 10.64898/2026.12.04.771497

**Authors:** Shuaiqi Song, Tarun Agarwal, Bing Ren, Shengbo Guo, Yongshun Lin, Jizhong Zou, Ian Hand, Alice Song, Muhammad Mohiuddin, James D. Lee, Lijie Grace Zhang

## Abstract

Residual stress-driven four-dimensional (4D) bioprinting can produce constructs with prescribed bending angles that conform to complex tissue and organ geometries. Even for similar target curvatures, the required construct thickness and effective structural stiffness may differ. However, varying these properties with a single bioink system while achieving comparable bending angles has not been systematically investigated. Here, a spatially differential deposition strategy based on graded infill distances was developed. Programmable deposition was achieved by varying the infill distance combination, total layer number, layer ratio, and infill direction. A ternary bioink based on Ca²⁺-pre-crosslinked sodium alginate was formulated for high fidelity extrusion printing. Differential deposition produced an effective shrinkage mismatch during crosslinking, generating residual stress that drove programmable shape morphing. The Timoshenko bilayer model was reparametrized using printing parameters. A two-stage empirical model was developed to predict bending occurrence and quantify the relationship between printing parameters and bending angle. For a given target angle, the model identified multiple parameter combinations, enabling variation in construct thickness and effective structural stiffness while maintaining comparable deformation. The constructs also exhibited reversible bending in response to solvent exchange. As a proof of concept, a self-rolling cardiac patch was fabricated that conformed more closely to a curved heart model than a flat control. Human induced pluripotent stem cell-derived cardiomyocytes and human umbilical vein endothelial cells were seeded onto the patch and cultured over 7 days, with the cardiomyocytes maintaining spontaneous calcium activity. This strategy provides an approach for fabricating 4D bioconstructs with programmable deformation, geometric adaptability, tunable structural properties, and cytocompatibility.

## 1. Introduction

The continued development of 3D bioprinting technologies has greatly expanded their applications in the repair and regeneration of complex tissues and organs [1–7]. Building upon 3D bioprinting, 4D bioprinting introduces a temporal dimension, enabling printed constructs to undergo predictable changes in shape and structure in response to specific stimuli [4–12]. This capability offers a promising strategy for improving the geometric adaptation of tissue engineered constructs to target tissues and organs.

From a mechanical perspective, shape transformation in 4D printed constructs involves changes in their internal stress and strain distributions [8]. Some of these internal stresses are generated during fabrication and remain in the construct as residual stresses[9]. When an appropriate external stimulus is applied, the relaxation or redistribution of these residual stresses can drive geometric reconfiguration at the structural scale [10]. However, in conventional additive manufacturing, residual stresses are generally regarded as undesirable as they may compromise structural stability and deformation controllability [11] and are therefore often suppressed or eliminated [12]. By contrast, when their spatial distribution and magnitude are appropriately engineered, residual stresses can serve as internal driving forces for programmable shape morphing in 4D printed constructs [13].

Based on this concept, recent studies have attempted to utilize residual stress fields to achieve predictable control over deformation modes, curvature, and direction [14–18]. Within photocurable systems, existing studies have explored different strategies for constructing residual stress fields. For instance, Cui et al. employed stereolithography (SLA) to create residual stress fields through photopolymerization, and the curvature was tuned by modulating the printing speed, which effectively altered the ultraviolet (UV) exposure conditions and enabled controllable bending behaviors [19]. In another study, digital light processing (DLP) was utilized to print photocurable materials to achieve spatiotemporally controllable shape morphing at room temperature by precisely regulating the UV exposure time [20]. In addition, Xu et al. combined photolithography with localized curing of precursors containing UV absorbers, introducing a network density gradient and asymmetric shrinkage across the thickness direction, which established a stable internal stress field in hydrogel sheets [21]. Besides the above photocuring strategies, residual stresses have also been introduced in thermoplastic shape memory polymer systems through thermally induced shrinkage and orientation mismatch. For example, Liang et al. employed polylactic acid (PLA) shape memory polymers, embedding anisotropic residual stress fields by an extrusion-based printer and achieved programmable self-folding from planar sheets to non-Euclidean surfaces [22]. Overall, these studies demonstrate that programming residual stress fields is an effective strategy for controlling 4D shape transformation.

Although existing 4D printing strategies can regulate the shape deformation of constructs by adjusting material composition, local crosslinking conditions, and printing architecture, most related studies focus on the relationship between a specific parameter combination and a single deformation response [23–26]. A multi-parameter equivalent design for a prescribed target deformation has not yet been sufficiently investigated. For tissue-engineering applications, tissue defects with similar surface curvatures may have different requirements for construct thickness and mechanical support due to differences in local tissue properties and load-bearing demands [27]. Therefore, it remains challenging to adjust construct thickness and effective structural stiffness while maintaining the same target bending angle.

Based on this consideration, a mechanics-guided 4D bioprinting strategy was developed using a single bioink formulation with gradient infill distance as the primary design variable. Varying the through thickness infill distribution regulates local deposition density, differential shrinkage, and effective structural stiffness and these changes regulate bending deformation driven by internal stress. Following bioink optimization, the effects of gradient infill distance combinations, total layer number, and layer ratio on bending were systematically investigated. A predictive model relating these parameters to bending angle was then established. Moreover, for a given target angle, the model identifies multiple equivalent parameter combinations, allowing construct thickness and effective structural stiffness to be varied without changing the target deformation. As a proof-of-concept, a 4D cardiac patch conforming to a curved cardiac surface was fabricated. Human induced pluripotent stem cell-derived cardiomyocytes (hiPSC-CMs) and human umbilical vein endothelial cells (HUVECs) were seeded onto the patch to establish a co-culture system and evaluate its cytocompatibility and cellular behavior. Overall, this study provides a multi-parameter design for 4D printed tissue constructs that combine prescribed geometric adaptation with tunable structural performance.

## 2. Materials and Methods

### 2.1 Synthesis of Gelatin Methacrylate (GelMA) and Bioink Preparation

GelMA was synthesized following a previously described procedure [28]. Briefly, Type A gelatin derived from porcine skin (Sigma-Aldrich) was dissolved in phosphate-buffered saline (PBS, pH 7.4) at 50 °C to achieve a 10% (w/v) gelatin solution. Methacrylic anhydride (10 mL; Sigma-Aldrich) was added dropwise to the gelatin solution. The mixture was maintained at 50 °C for 2 hours to promote methacrylation. Following the reaction, the mixture was subjected to dialysis against deionized water for 7 days at 50 °C to remove unreacted methacrylic anhydride and byproducts. The dialyzed solution was subsequently lyophilized to obtain GelMA, which was stored at room temperature until further use.

Pre-crosslinked Alginate, GelMA and Poly (ethylene glycol) diacrylate (PEGDA) AGP bioinks were prepared in 10 mL batches as follows. Sodium alginate powder (3%, 4%, or 5% w/v; Sigma-Aldrich) was dissolved in 5 mL of sterile saline under continuous stirring. Lyophilized GelMA (5% w/v) was then incorporated and fully solubilized at 50 °C with continuous agitation. PEGDA (0%, 5%, 10%, and 15%; Sigma-Aldrich) was subsequently incorporated, and the total volume was adjusted to 8 mL. Separately, calcium chloride (CaCl_2_) solutions (0%, 0.5%, and 1.0%, w/v) were prepared, and 2 mL of each solution was slowly added dropwise into the 8 mL AGP solution under stirring, yielding bioinks with final CaCl_2_ concentrations of 0%, 0.1%, and 0.2%. The mixtures were stirred for at least 4 hours to achieve uniform pre-crosslinking. To remove entrapped air and improve homogeneity, the pre-crosslinked bioinks were centrifuged at 3000 rpm for 3 minutes, reheated at 50 °C to reduce viscosity, and mixed with a spatula; this cycle was repeated three to four times. The prepared pre-crosslinked bioinks were stored at 4 °C until use. For preliminary studies, PEGDA free Alginate/GelMA (AG) bioinks were prepared in an analogous manner. All bioinks contained 1% (w/v) Irgacure 2959 (Sigma-Aldrich) as the photoinitiator. Detailed compositions of each bioink are listed in **Table 1**.

**Table 1.**
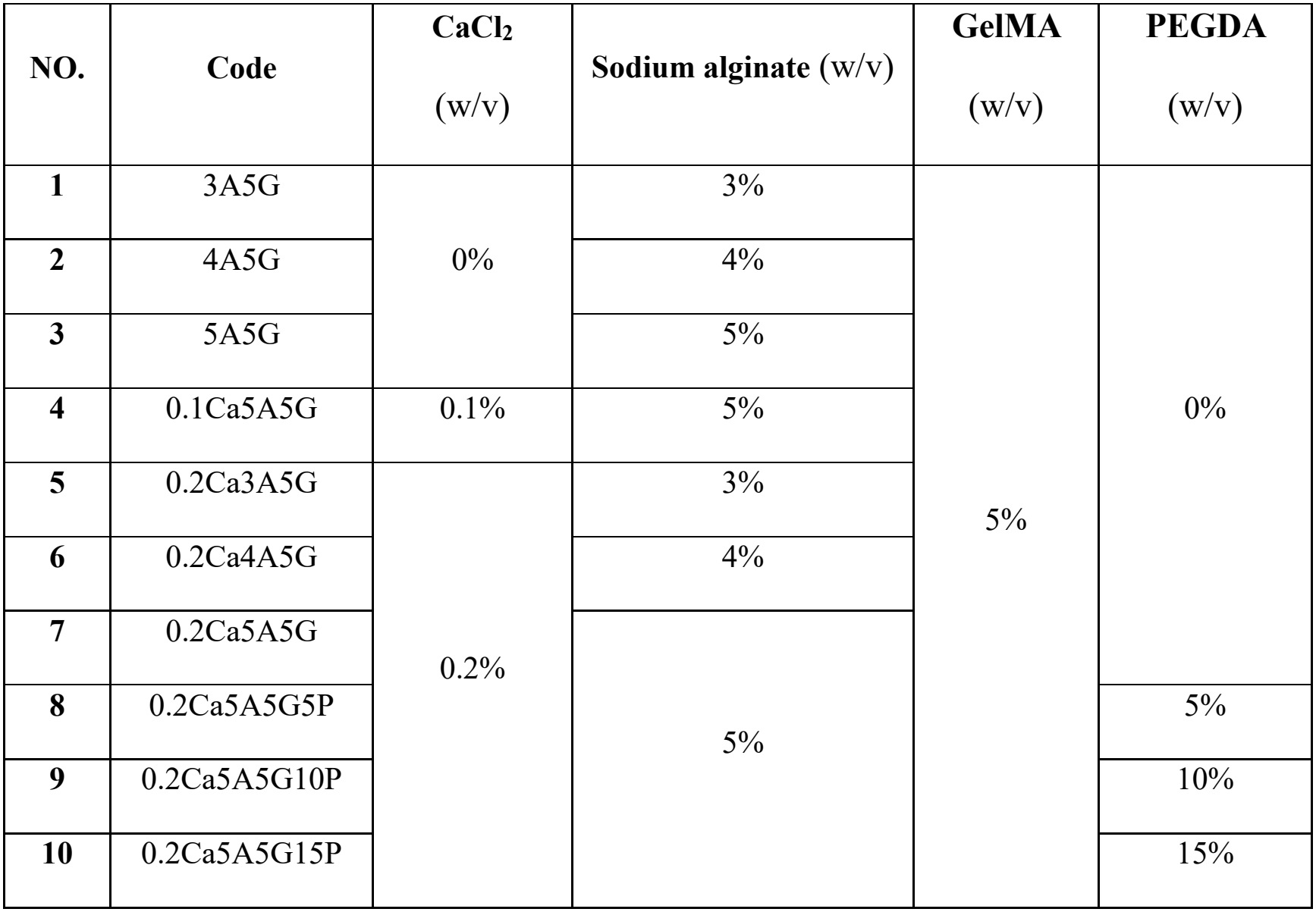
Bioink compositions used to print constructs with gradient infill distances.

| **NO.** | **Code** | **CaCl<sub>2</sub>**<br>(w/v) | **Sodium alginate** (w/v) | **GelMA**<br>(w/v) | **PEGDA**<br>(w/v) |
|---|---|---|---|---|---|
| **1** | 3A5G | 0% | 3% | 5% | 0% |
| **2** | 4A5G |  | 4% |  |  |
| **3** | 5A5G |  | 5% |  |  |
| **4** | 0.1Ca5A5G | 0.1% | 5% |  |  |
| **5** | 0.2Ca3A5G | 0.2% | 3% |  |  |
| **6** | 0.2Ca4A5G |  | 4% |  |  |
| **7** | 0.2Ca5A5G |  | 5% |  |  |
| **8** | 0.2Ca5A5G5P |  |  |  | 5% |
| **9** | 0.2Ca5A5G10P |  |  |  | 10% |
| **10** | 0.2Ca5A5G15P |  |  |  | 15% |

### 2.2 Bioink Characterization

Fourier transform infrared spectroscopy (FTIR, Thermo Scientific) was used to analyze the functional groups present in the bioink. Lyophilized samples were first pulverized using liquid nitrogen and subsequently analyzed in the spectral range of 4000 cm⁻¹ to 800 cm⁻¹ using the attenuated total reflectance (ATR) mode.

Scanning electron microscopy (Teneo LV SEM, Thermo Scientific) was employed to characterize the surface morphology and cross-sectional pore architecture of the bioink constructs post-crosslinking. Before SEM observation, all samples were lyophilized and sputter-coated with a ∼2 nm Au layer to enhance electrical conductivity. SEM observation was performed under a 2 kV accelerating voltage, and high-magnification micrographs were acquired for microstructural analysis.

Rheological measurements of AG and AGP bioinks were performed using a modular compact rheometer (Modular Compact Rheometer 302, Anton Paar). First, an amplitude sweep measurement was conducted under a constant angular frequency of ω = 10 s^−1^ with shear strain ranging from γ = 0.001 to 1 to determine the linear viscoelastic region (LVER). Subsequent frequency sweep measurements were conducted over an angular frequency range of 0.1-100 rad/s under a constant shear strain of γ = 0.01. The evolution of the storage modulus (G’) and loss modulus (G”) was quantified to evaluate the frequency-dependent viscoelastic properties of the bioinks. Finally, thixotropic behavior was evaluated through an oscillatory strain sweep under alternating shear conditions: low shear strain (γ = 0.01, ω = 10 rad/s) and high shear strain (γ = 2.50, ω = 10 rad/s).

The tensile properties of dumbbell-shaped specimens (20 × 10 × 2 mm central gauge section) cast from 0.2% CaCl_2_ pre-crosslinked AGP bioink (0.2CaAGP) were measured on a 6800 Series universal testing system (68TM-5, INSTRON) equipped with a 5 kN load cell. Specimens were secured in pneumatic grips at 50 psi with a preload of 0 N and pulled under uniaxial tension at a crosshead speed of 1 mm/min to failure. Young’s modulus was calculated from the linear portion of the stress–strain response by linear regression.

### 2.3 4D Printing

#### 2.3.1 CAD Design of 4D Construct

A 3D CAD model with dimensions of 20 × 20 × 5 mm³ (length × width × height) was designed in SolidWorks version 2024 and processed using the slicing software provided with the extrusion-based bioprinter (Allevi 2, 3D Systems). The model was sliced into a mesh-like construct using a standard line infill pattern, with infill distances set to 0.6 mm, 0.8 mm, and 1.0 mm, and infill directions of 0° and 45°, while the infill angles were fixed at 0°/90°. The sliced model was exported as a G-code file, which was then manually edited to remove excess layers, retaining only the first 2, 4, or 6 layers. Additional editing was performed to generate multiple constructs by combining different infill distances, resulting in 0.6 mm/0.8 mm, 0.8 mm/1.0 mm, and 0.6 mm/1.0 mm configurations, each fabricated with three different layer ratios: 1:1, 1:3, and 1:5. All modified G-code files were visualized and verified using Zupfe G-code Viewer.

#### 2.3.2 4D Construct Fabrication and Post-processing Strategy

The generated G-code files were loaded into the bioprinter, and the bioink was loaded into a 10 mL syringe fitted with a 22G nozzle. The syringe was then mounted onto the extrusion module of the bioprinter for fabrication. Upon completion, the constructs were subjected to an initial ultraviolet (UV) crosslinking step, followed by gentle detachment from the printing platform, at which point they exhibited pronounced dynamic deformation. The constructs were subsequently immersed in a 2% (w/v) calcium chloride solution to achieve complete crosslinking. G-code files corresponding to other printing models were prepared following the same procedure (**Fig. 1**). Specific printing parameters and post-processing details are summarized in **Supplementary Table 1**.

**Fig. 1.**
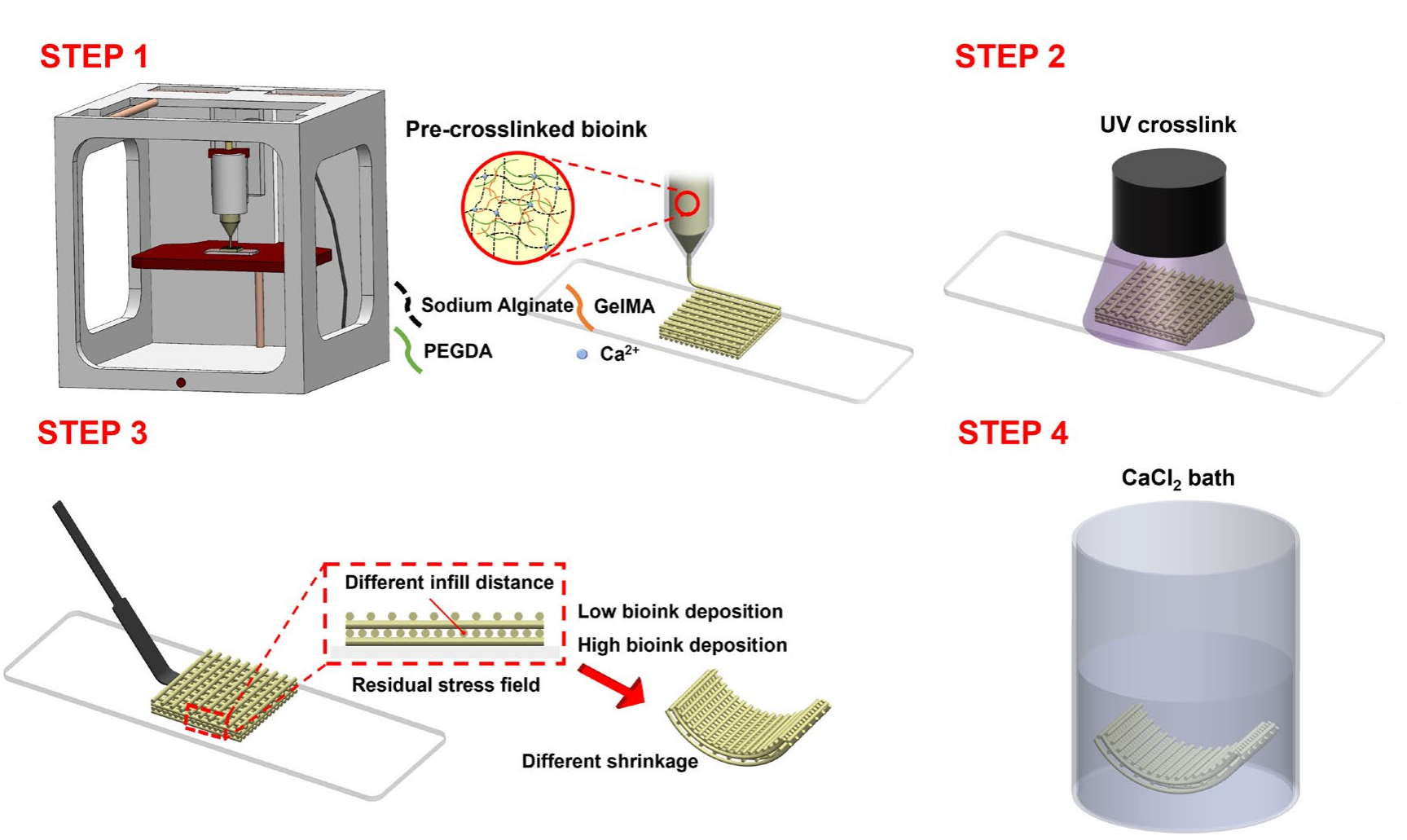
Schematic illustration of the process for fabricating 4D construct with tunable curvature using graded infill distances.

#### 2.3.3 4D Construct Characterization

The 4D bending angle (θ) was quantified from side-view images and defined as the included angle between the extensions of the two short edges of each construct. Images were imported into and analyzed in ImageJ and spatially calibrated using the scale bar. Briefly, two straight lines were fitted along the two short edges and extended to their intersection, and the angle was then obtained using the Angle tool. To minimize measurement variability, photographs were acquired at a fixed working distance with the viewing direction perpendicular to the sample plane. Filament dimensions and pore geometries were measured from optical micrographs of the printed constructs using the same software. Printing fidelity was further evaluated by calculating the printability coefficient (Pr) from the pore perimeter (P) and pore area (A) according to the following equation [29]:

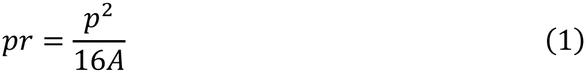

### 2.4 Theoretical Analysis and Empirical Modeling of Bending Deformation

The classical Timoshenko bilayer model was used to compare bending trends among the printed constructs. The dense and sparse grid regions were represented as two homogeneous layers with effective properties and perfect interfacial bonding. The bilayer curvature *κ* was calculated as [30]:

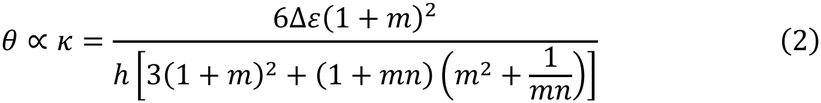

Here, ℎ is the total bilayer thickness and Δ*ε* is the difference in free strain mismatch. The parameters *m* and *n* are the layer-thickness ratio and effective modulus ratio, respectively. The model was then reparametrized using printing variables. The model reparameterization procedure is detailed in **Supplementary Note S1**.

A two-stage empirical model was developed to screen for observable bending and estimate bending angles. In the first stage, an empirical screening function was used to calculate *G*. Configurations with zero or negative *G* values were assigned a predicted angle of zero degrees. For positive *G* values, a regression model provided the angle estimate *D*. The final prediction was defined as:

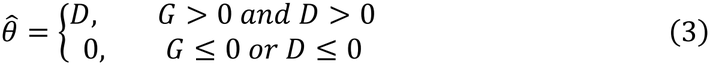

Here, *G* is the empirical screening-function output, and *D* is the angle estimated by the second-stage regression model. The regression model was fitted to data from eight configurations with measurable bending. Four additional configurations were used to evaluate its predictions. These configurations were excluded from regression fitting. The calculation procedure for the two-stage empirical model is detailed in **Supplementary Note S2**.

### 2.5 HUVEC Culture and hiPSC Cardiomyocyte Differentiation

HUVECs (Thermo Fisher Scientific) were cultured under standard conditions (37 °C, 5% CO₂, and 95% humidity) in human large vessel endothelial cell basal medium (Thermo Fisher Scientific) supplemented with 10 mL of low serum growth supplement (LSGS, Thermo Fisher Scientific). The medium was changed every two days. Cells were passaged when they reached 75%-80% confluence in T-25 flasks using standard subculture procedures.

hiPSC-CMs were differentiated from human induced pluripotent stem cells (hiPSCs) provided by the National Heart, Lung, and Blood Institute of the National Institutes of Health (Bethesda, MD, USA) [31]. Specifically, hiPSCs were maintained on Matrigel (Corning)-coated plates in Essential 8 medium (Thermo Fisher Scientific) with daily medium changes and expanded to approximately 80-90% confluence prior to differentiation. For hiPSC differentiation, TeSR^TM^-E5 Pluripotent Stem Cell medium (STEMCELL) supplemented with chemically defined lipid concentrate (1:100; Thermo Fisher Scientific) and penicillin-streptomycin (1:100; Thermo Fisher Scientific) was used as the basal differentiation medium for all subsequent stages. On day 0, the basal differentiation medium was supplemented with 5 μM CHIR99021 (Tocris). On day 1, the same basal differentiation medium was supplemented with 0.6 U/mL heparin (Sigma-Aldrich). From days 2 to 4, the basal differentiation medium was supplemented with 0.6 U/mL heparin and 3 μM IWP2 (Tocris) and replaced daily. On days 5 and 6, cells were maintained in the basal differentiation medium supplemented with 0.6 U/mL heparin. After day 7, differentiated cardiomyocytes were maintained in the basal differentiation medium supplemented with 20 μg/mL insulin (Sigma-Aldrich) for subsequent experiments.

### 2.6 *In Vitro* Evaluation of 4D Cellularized Constructs

The 4D-printed constructs were cut into circular discs with a diameter of 8 mm. The samples were exposed to ultraviolet (UV) irradiation for 1 hour in a biosafety cabinet, disinfected with 75% isopropanol (IPA), and rinsed three times with phosphate-buffered saline (PBS). The disinfected constructs were subsequently immersed in PBS and incubated overnight to further remove residual IPA. Prior to cell seeding, the constructs were rinsed five additional times with PBS to ensure complete hydration. To enhance cell attachment, the surfaces of the constructs were coated with Matrigel diluted to 1 mg/mL and incubated for 1 hour under standard culture conditions to allow formation of a uniform coating.

HUVECs and hiPSC-CMs were separately seeded onto the surfaces of the constructs at a density of 1 ×10^5^ cells per construct. For co-culture experiments, hiPSC-CMs and HUVECs were seeded together at a ratio of 3:1 while maintaining the same total seeding density per construct. Cell viability and attachment of both HUVECs and hiPSC-CMs were evaluated using Calcein AM staining (Thermo Fisher Scientific). Calcium transient analysis was performed using the Fluo-4 calcium indicator (Thermo Fisher Scientific) to assess the functional activity of hiPSC-CMs. Fluorescence images were acquired using a Zeiss LSM 710 confocal laser scanning microscope, and high-resolution images of the 3D cellular distribution were generated using ZEN Blue Edition software. Calcium transient curves were subsequently obtained and analyzed using ImageJ. The proliferation of HUVECs and hiPSC-CMs was assessed separately on days 1, 3, and 7 by incubating samples for 4 hours in fresh medium containing 10% Cell Counting Kit-8 (CCK-8; Dojindo, Japan) reagent. Absorbance was then measured at 450 nm with a UV–visible spectrophotometer (Thermo Scientific, USA).

At days 1 and 7 of culture, immunofluorescence staining was performed to evaluate the phenotypic and functional characteristics of cardiomyocytes and endothelial cells. At the designated time points, cell-seeded constructs were fixed with 4% paraformaldehyde for 20 minutes. The samples were then permeabilized with 0.1% Triton X-100 for 15 minutes and blocked for 2 hours in PBS containing 1% bovine serum albumin (BSA) and 0.1% Tween 20. The constructs were subsequently incubated with primary antibodies overnight at 4 °C. Following primary antibody incubation, the samples were incubated with the corresponding secondary antibodies for 2 hours at room temperature in the dark, followed by nuclear counterstaining with DAPI (1:1000) for 5 minutes. All fluorescence images were acquired using a confocal laser scanning microscope. Primary antibodies used in this study were purchased from Abcam and included anti-α-actinin (1:500), anti-CD31 (PECAM-1; 1:500), and anti-cardiac troponin T (cTnT; 1:500). Secondary antibodies were purchased from Thermo Fisher Scientific and included goat anti-mouse Alexa Fluor 594 (1:1000) and goat anti-rabbit Alexa Fluor 488 (1:1000).

### 2.7 Statistical Analysis

All data are presented as the mean ± standard deviation (SD). Statistical analysis was performed using one-way analysis of variance (ANOVA) followed by Tukey’s post-hoc test, and results were considered statistically significant at *p < 0.05, **p < 0.01, and ***p < 0.001.

## 3. Results and Discussion

### 3.1 Selection and Printability Evaluation of Bioinks

To balance printability and cytocompatibility, an AG composite hydrogel was selected as the base bioink system for our extrusion-based bioprinting. GelMA contains arginine-glycine-aspartic acid (RGD) adhesive sequences and enzymatically degradable sites, which provide cell adhesiveness, biocompatibility, and degradability [32, 33]. Alginate exhibits shear-thinning behavior, thereby facilitating extrusion and supporting filament retention after deposition [34].

To explore the effect of alginate concentration on the rheological behavior of the AG bioink, three composite bioinks were prepared: 3% Alginate/5%GelMA (3A5G), 4% Alginate/5%GelMA (4A5G), and 5% Alginate/5%GelMA (5A5G). Subsequently, thixotropy tests were performed on the three bioinks at room temperature. The results showed that increasing alginate concentration increased the overall viscoelastic moduli of the bioinks (**Fig. 2A**). Among the three formulations, 5A5G exhibited the highest viscoelastic moduli, however, its G″ remained higher than its G′ throughout the tested stress range, indicating a liquid-like response dominated by viscous dissipation. This behavior limits the ability of deposited filaments to retain their shape [35, 36]. Thus, increasing alginate concentration alone was insufficient to provide the recoverable gel-like behavior required for high-fidelity printing. CaCl_2_ pre-crosslinking was therefore to increase the elastic contribution through partial ionic crosslinking of alginate.

**Fig. 2.**
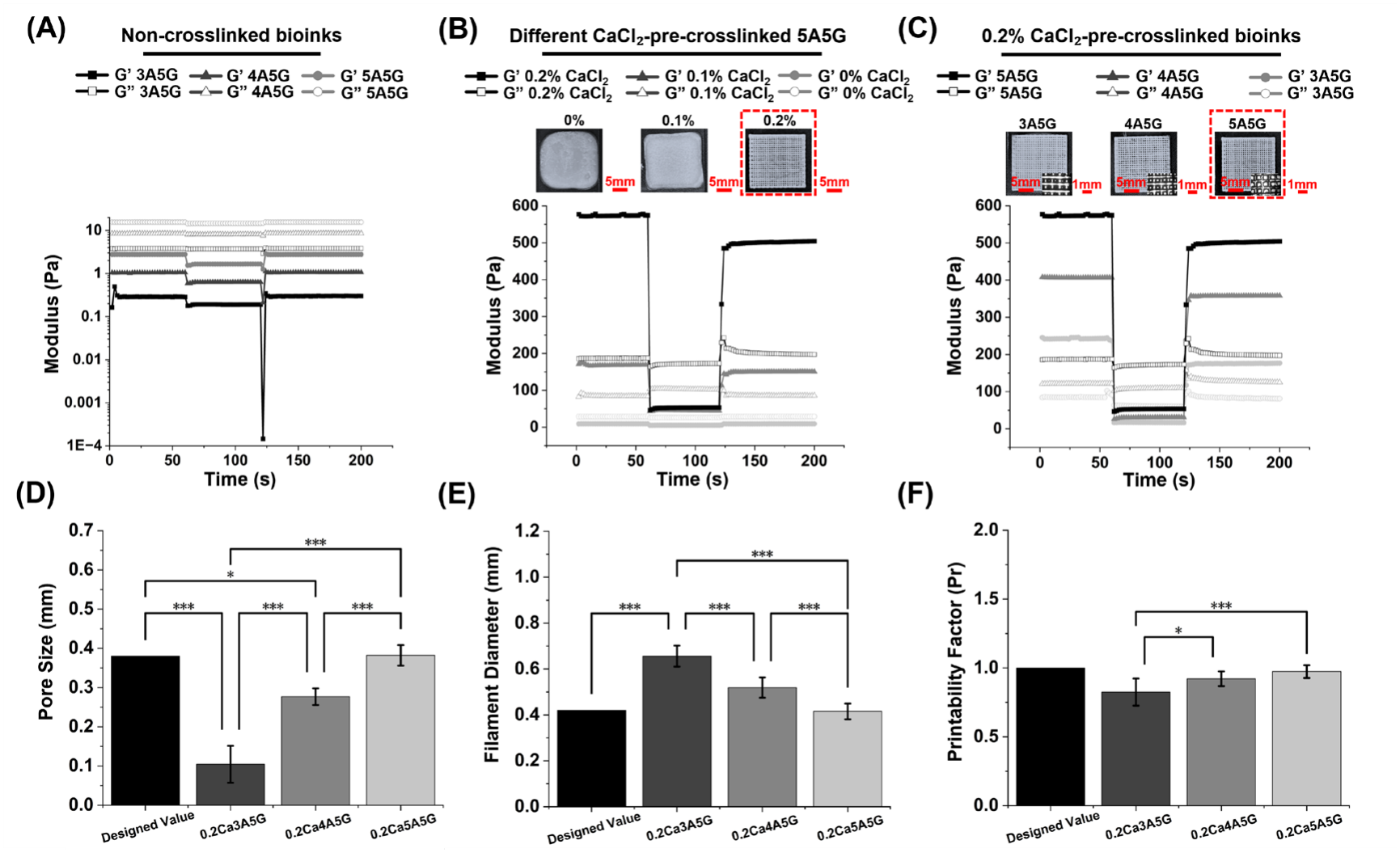
Printability evaluation of CaCl_2_ pre-crosslinked AG bioinks based on printed grid constructs. Representative rheological states of 3A5G, 4A5G, and 5A5G under low and high shear strain: (**A**) without pre-crosslinking, (**B**) 5A5G prepared with 0%, 0.1%, and 0.2% CaCl_2_ pre-crosslinking, along with corresponding photographs of printed constructs (inset images); (**C**) 3A5G, 4A5G and 5A5G prepared with 0.2% CaCl_2_ pre-crosslinking along with corresponding photographs of printed constructs (inset images). Quantitative printability metrics of 0.2CaAG constructs, including (**D**) pore size, (**E**) filament diameter, and (**F**) printability factor. Experimental data are shown as the mean ± SD, n = 9; *p < 0.05, **p < 0.01, and ***p < 0.001.

Previous studies have shown that CaCl_2_ pre-crosslinking can improve the printability and structural fidelity of alginate-based bioinks, whereas excessive pre-crosslinking may hinder homogeneous mixing [37, 38]. Therefore, 5A5G bioinks pre-crosslinked with 0%, 0.1%, and 0.2% CaCl₂ were evaluated. Rheology testing showed that, compared with the 0% CaCl_2_ condition, both G’ and G” increased in the 0.1% and 0.2% groups, and G’ remained higher than G” under low-shear conditions (**Fig. 2B**). Under high-shear disturbance, G’ rapidly decreased and became lower than G”, indicating a viscosity-dominated response that supports continuous extrusion. When the condition returned to low shear, G’ increased rapidly, restoring an elastic-dominant state and reaching a stable level. Townsend et al. reported that a recovery of ∼85% can be considered sufficient structural elasticity for reliable extrusion printing [39]. Based on our calculations, only 0.2Ca5A5G recovered to 83.5 ± 1.31% of its initial G′ within 4 s, which is the closest to the 85% benchmark. The printed constructs showed that 0.2Ca5A5G achieved high printing fidelity, continuous filaments, and strong interlayer bonding (**Fig. 2B inset**). Therefore, 0.2% CaCl_2_ pre-crosslinking was selected for the subsequent comparison of bioinks with different alginate concentrations.

Using the selected 0.2% CaCl_2_ pre-crosslinking condition, the effect of alginate content on bioink printability was further evaluated using 0.2Ca3A5G, 0.2Ca4A5G, and 0.2Ca5A5G. Rheological tests showed a consistent decrease in both G’ and G” as alginate concentration decreased under low- and high-shear conditions (**Fig. 2C**). Despite the reduction in moduli, all pre-crosslinked inks remained viscosity-dominant at high shear (G” > G’) and elasticity-dominant at low shear (G’ > G”). However, the G’ recovery within 4 s declined from 83.5 ± 1.31% for 0.2Ca5A5G to 81.4 ± 5.42% for 0.2Ca4A5G and 69.5 ± 4.23% for 0.2Ca3A5G, indicating reduced recovery and stability. Structural analysis further showed that pore size increased from 104.29 ± 47.13 μm in 0.2Ca3A5G to 382 ± 26 μm in 0.2Ca5A5G, whereas filament diameter decreased from 656 ± 46 μm to 415 ± 34 μm. The printability factor increased with increasing alginate concentration; however, none of the three formulations showed a significant difference from the designed value, indicating that all formulations exhibited good printability. (**Fig. 2D-F**). Nevertheless, 0.2Ca5A5G exhibited the highest rheological recovery and the smallest filament diameter, indicating reduced filament spreading and improved structural retention. Therefore, 0.2Ca5A5G was selected as the base formulation for subsequent experiments.

### 3.2 PEGDA-Based 4D Bioink Properties

Although 0.2Ca5A5G exhibited suitable printability, alginate and GelMA undergo only limited volumetric shrinkage during crosslinking [40, 41]. PEGDA with an average molecular weight of 700 was therefore introduced to enhance the shrinkage driving force. PEGDA is a diacrylate-terminated photocrosslinkable macromer that forms a dense covalent network through free-radical polymerization, accompanied by polymerization-induced volumetric shrinkage [42]. During photocrosslinking, the GelMA/PEGDA covalent network forms within the CaCl_2_ pre-crosslinked alginate matrix. Mechanical coupling with the alginate ionic network allows polymerization-induced shrinkage to be transferred through the composite hydrogel [43, 44]. Deposition density may influence the amount of shrinkable network per unit area within each layer. Consequently, regions with different deposition densities may exhibit different effective shrinkage responses. Under interlayer constraints, this shrinkage mismatch may contribute to the development of residual stress. PEGDA also changes the stiffness of the hydrogel [19]. The resulting curvature therefore depends on both the shrinkage mismatch and structural flexural rigidity. To assess the influence of PEGDA content, PEGDA was added to the 5A5G bioink at concentrations of 0%, 5%, 10%, and 15% (w/v). Each formulation was pre-crosslinked with 0.2% CaCl₂, resulting in four composite bioinks: 0.2Ca5A5G0P, 0.2Ca5A5G5P, 0.2Ca5A5G10P, and 0.2Ca5A5G15P.

Amplitude sweep tests conducted at 26 °C revealed that within the strain range of 0.001-1, both G’ and G” increased significantly with rising PEGDA concentration, particularly in the low-strain region (<0.1) **(Fig. 3AI)**. All bioinks exhibited strain-independent linear viscoelastic responses below 0.1 strain, which was therefore identified as the LVER. Based on this, frequency sweep tests were performed at a strain of 0.01 to assess the frequency-dependent rheological responses of the four formulations from 0.1 to 100 rad/s (**Fig. 3AII**). Both G’ and G” increased with increasing frequency. Across the entire frequency range, G’ remained higher than G”, demonstrating an elasticity-dominated behavior characteristic of gel-like materials. To further simulate the “extrusion-pause-re-extrusion” mode encountered during the printing process, a three-interval thixotropy test was performed **(Fig. 3AIII)**. All formulations showed rapid structural recovery, supporting their suitability for extrusion printing.

**Fig. 3.**
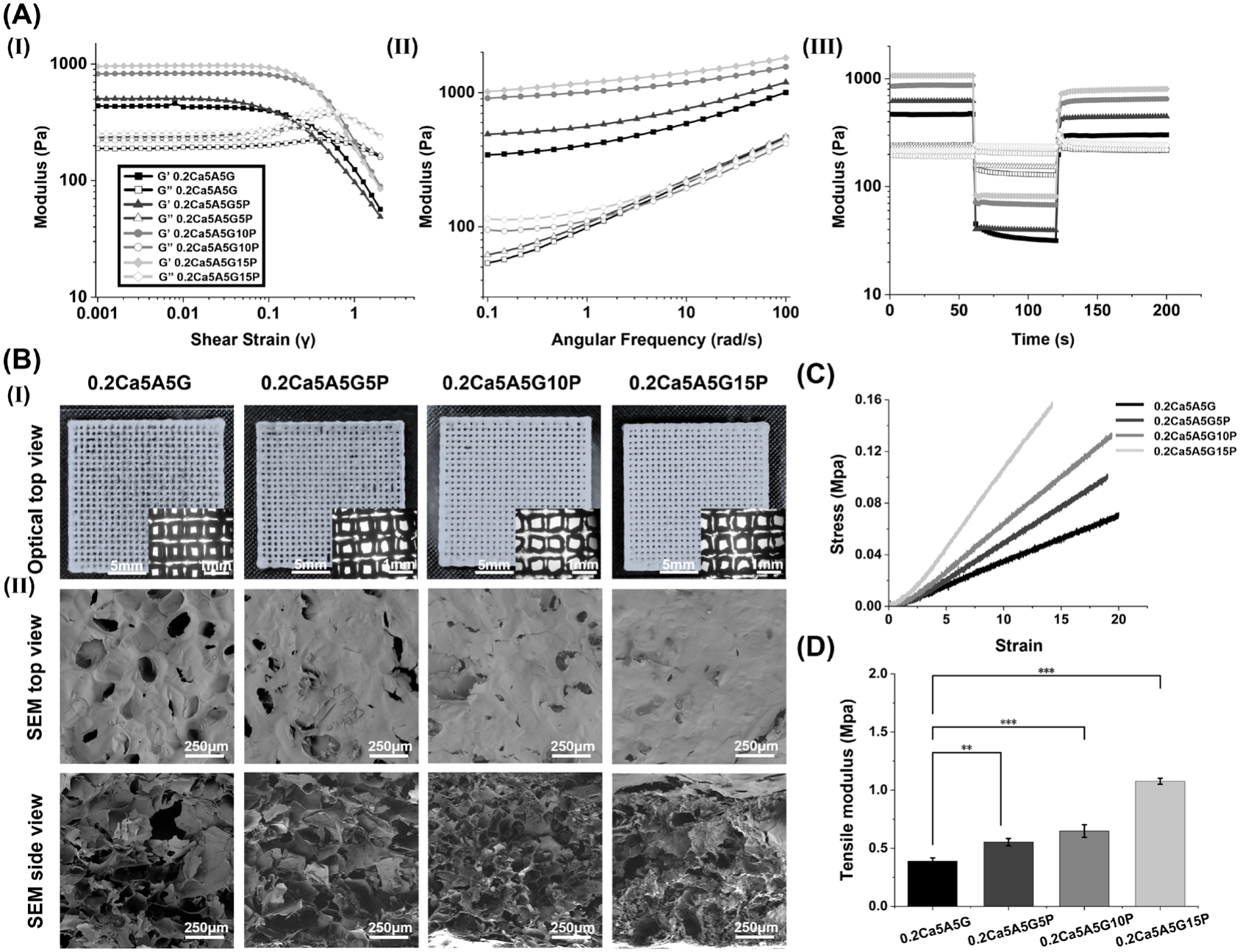
Characterization of 0.2Ca5A5G bioinks with different PEGDA contents. **(A)** Rheological properties of four bioinks containing different PEGDA concentrations measured at 26 °C, including **(I)** amplitude sweep, **(II)** frequency sweep, and **(III)** thixotropy tests. G’ and G” represent the storage and loss modulus, respectively. **(B)** Representative **(I)** macroscopic images, optical microscopy images (inset), and **(II)** SEM images (top and side views) of samples for evaluating macroscopic printing fidelity and microscopic structural features. **(C)** Uniaxial tensile stress-strain curves of different bioinks. **(D)** Average Young’s modulus of each group determined by uniaxial tensile testing. Data are presented as the mean ± SD, n=3, **p < 0.01 and ***p < 0.001.

Printing performance of the four bioink formulations was further evaluated by fabricating 2 × 2 cm grid constructs with four printed layers. Macroscopic and optical images showed high printing fidelity and good overall structural integrity for all formulations **(Fig. 3BI and Supplementary Fig. 1A-1BII).** Across the evaluated infill distances, the printability factors of the four bioinks remained around 1 (**Supplementary Fig. 1BIII)**. These results suggest that incorporating PEGDA within the tested concentration range had little effect on the printing performance of the 0.2Ca5A5G base formulation.

Top- and side-view SEM images suggested a gradual increase in apparent network density with increasing PEGDA content (**Fig. 3BII**). To assess the corresponding mechanical changes, fully cured standard dog-bone specimens were subjected to uniaxial tensile testing. Young’s modulus increased significantly with PEGDA content, rising from 0.38 ± 0.018 MPa at 0% PEGDA to 1.07 ± 0.036 MPa at 15% PEGDA (**Fig. 3C-D**). Together, the SEM and tensile results indicate that PEGDA incorporation was associated with a denser apparent microstructure and higher Youngs modulus. FTIR spectra of 0.2Ca5A5G and 0.2Ca5A5G5P showed no new absorption bands or peak shifts, supporting their chemical compatibility after the incorporation of 5% PEGDA (**Supplementary Fig. 2**).

### 3.3 4D Structural Deformation

After optimizing material composition and printability, the effects of PEGDA concentration and printing parameters on residual stress development and the resulting deformation were investigated. Different infill distances were incorporated within a single construct to generate a deposition-density contrast. This path-based strategy directly linked the printing path design to regional effective stiffness, enabling programmable mechanical heterogeneity. The resulting differences in local deposition also resulted in a mismatch in crosslinking-induced contraction, generating a residual-stress gradient that drove shape morphing. To evaluate this strategy, all samples were designed as 2 cm × 2 cm bilayer grid constructs comprising two regions with different infill distances and were printed at room temperature using four optimized pre-crosslinked bioinks. The lower and upper regions had infill distances of 0.8 mm and 1.0 mm, respectively, with a fixed layer-number ratio of 1:1. Constructs containing 2, 4, or 6 total layers were evaluated (**Fig. 4A**). Under these conditions, spontaneous bending was observed only at PEGDA concentration of 10% and 15%, whereas samples containing 0% and 5% PEGDA remained nearly flat. All deformed constructs bent toward the region with the smaller infill distance (0.8 mm), suggesting that the bending direction was governed by the crosslinking-induced contraction mismatch between the two regions. At lower PEGDA concentrations, the limited volumetric shrinkage likely generated insufficient internal stress to produce macroscopic bending [30].For the two PEGDA concentrations that produced bending, the extent of deformation also depended on the total layer number. At 10% PEGDA, the 2-layer construct exhibited a bending angle of 174.33° ± 13.37°. As the total layer number increased to 4 and 6, the extent of bending progressively decreased, reaching 0° in the 6-layer construct. At 15% PEGDA, the bending angles of the 2-, 4-, and 6-layer constructs were 374.73° ± 13.62°, 163.29° ± 10.49°, and 42.41° ± 1.98°, respectively.

**Fig. 4.**
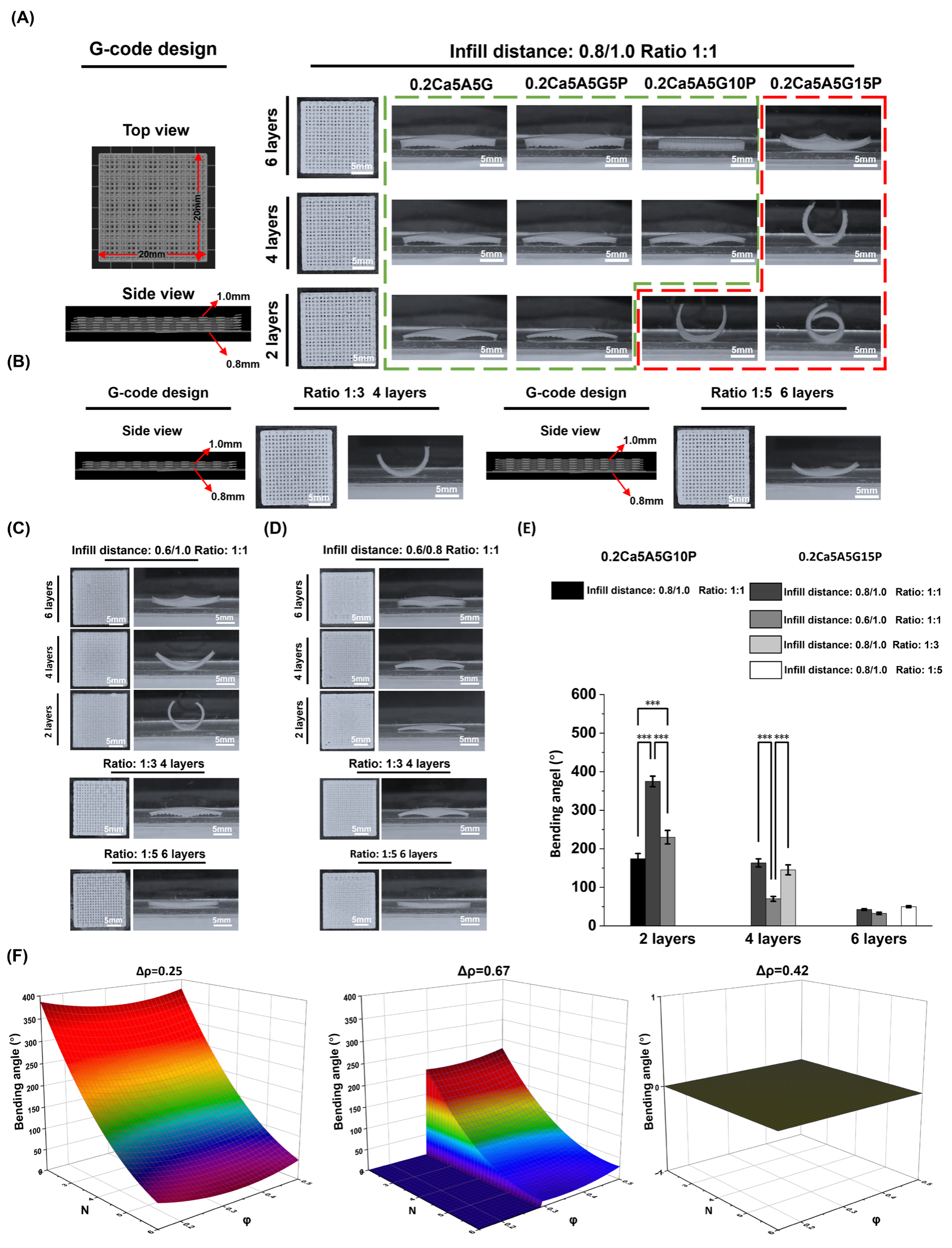
Effects of printing parameters on construct deformation and model-predicted bending behavior. **(A)** Programmable G-code designs based on an infill-distance combination of 0.8 mm/1.0 mm and the corresponding printed constructs. Constructs were printed using the 0.2Ca5A5GP bioink with a fixed layer ratio of 1:1 and total layer numbers of 2, 4, and 6. Green dashed boxes indicate constructs showing no apparent macroscopic deformation after complete crosslinking, whereas red dashed boxes indicate constructs exhibiting pronounced bending. **(B)** Constructs printed with the 0.8 mm/1.0 mm infill-distance combination using a 1:3 layer ratio with four total layers and a 1:5 layer ratio with six total layers. **(C)** and **(D)** Deformation behavior of constructs with different layer ratios and total layer numbers using infill-distance combinations of 0.6 mm/1.0 mm and 0.6 mm/0.8 mm, respectively. **(E)** Bending angles of constructs with different infill-distance combinations, total layer numbers, and layer ratios. Data are presented as the mean ± standard deviation (SD), n = 3; ***p < 0.001. **(F)** Model-predicted bending-angle curves at three different Δρ values. In all photographs, the constructs are oriented such that bending occurs toward the region with the smaller infill distance.

Because 0.2Ca5A5G15P exhibited clear bending at a 1:1 layer-number ratio for total layer numbers of 2, 4, and 6, it was selected for further investigation. The effect of layer-number ratio on deformation was then examined. For the 4- and 6-layer constructs, the layer-number ratios between the 0.8 mm and 1.0 mm infill regions were adjusted to 1:3 and 1:5, respectively. Each construct was compared with a 1:1 construct having the same total number of layers. For the 4-layer construct, changing the layer-number ratio from 1:1 (2:2) to 1:3 reduced the bending angle from 163.29° ± 10.49° to 145.27°± 12.93°. In contrast, changing the ratio from 1:1 (3:3) to 1:5 in the 6-layer construct changed the bending angle from 42.41° ± 1.98° to 49.90°± 2.4°. No significant difference was observed between these two conditions **(Fig 4B)**. These results indicate that the effect of layer-number ratio depends on the total number of layers. The bending response reflects the balance between the mismatch-induced bending moment and the overall flexural rigidity. Both are affected by the relative thicknesses of the two regions and the total construct thickness.

To interpret the observed bending behavior, the classical Timoshenko bilayer beam model was used as a qualitative framework [45–48]. The dense and sparse grid regions were each homogenized as an equivalent layer. The effective free-shrinkage strain mismatch was assumed to depend on the deposition-density mismatch (Δ*ρ*). Under this assumption, the classical curvature equation was re-parameterized using Δρ, the total layer number (*N*), and the fraction of layers assigned to the dense region (*φ*). The resulting expression was simplified for the 0.8 mm/1.0 mm infill distance combination. This yielded a relation describing how the bending response varies with *N* and *φ*. The predicted trends were consistent with those observed experimentally. The detailed parameter conversion and mathematical derivation are provided in **Supplementary Note S1**. Additional constructs with infill distance combinations of 0.6 mm/1.0 mm and 0.6 mm/0.8 mm were also evaluated **(Fig. 4C-E)**. For the 0.6 mm/1.0 mm combination, observable bending occurred only when the two regions contained equal numbers of layers, namely 1:1, 2:2, and 3:3. The bending angle decreased with increasing total layer number, consistent with the trend predicted by the re-parameterized model. However, when the layer distribution was changed to 1:3 or 1:5, the measured bending angles approached 0°. No macroscopic bending was observed in any of the tested 0.6 mm/0.8 mm constructs. These results indicate that a nonzero deposition-density mismatch alone is insufficient to induce observable macroscopic bending. The final deformation is also affected by the total layer number and layer distribution.

To further describe both the occurrence and magnitude of bending, a two-stage empirical model was developed from the experimental data: the first stage determined whether observable bending occurred, and the second stage predicted the corresponding bending angle. The second-stage regression model was fitted using eight construct designs that exhibited measurable bending, yielding an *R*^2^ of 0.9992. The complete model expressions are provided in **Supplementary Note S2**. The response surfaces illustrate the combined effects of total layer number and layer distribution at fixed Δ*ρ* values **(Fig. 4F)**. At Δ*ρ* = 0.25 (0.8 mm/1.0 mm), the predicted bending angle decreased with increasing total layer number and varied nonlinearly with *φ*. At Δ*ρ* = 0.67 (0.6 mm/1.0 mm), the nonzero-bending region became narrower, with bending decreasing as *R* decreased or the total layer number increased. At Δ*ρ* = 0.42 (0.6 mm/0.8 mm), the predicted angle remained 0° throughout the evaluated range.

Additionally, the model’s predictive performance was further assessed using four additional construct designs excluded from regression fitting. These included layer arrangements of 1:2, 2:3, and 1:4 for the 0.8 mm/1.0 mm infill distance combination and a 1:2 arrangement for the 0.6 mm/1.0 mm combination **(Supplementary Fig. 3)**. When the eight fitting designs and four additional test designs were considered together, the pooled *R*^2^ remained high at 0.9873. These results demonstrate that the model maintained good predictive agreement when applied to layer arrangements that were not included in model fitting. Beyond predicting individual construct designs, the model identified alternative printing designs that produced comparable bending angles. For example, bending angles of 75.46° and 71.32° were predicted for the 0.6 mm/1.0 mm, 2:2 design and the 0.8 mm/1.0 mm, 2:3 design, respectively. The corresponding experimental average angles were 70.20° and 64.15°. These two designs contained four and five total layers, demonstrating that comparable deformation could be achieved at different construct thicknesses. Similarly, the six-layer 3:3 and 1:5 designs with an infill distance combination of 0.8 mm/1.0 mm produced predicted angles of 45.03° and 49.90°, respectively, despite their different layer distributions. Their corresponding experimental average angles were 42.41° and 49.90°. Because total layer number, infill distance combination, and layer distribution influence construct thickness and effective structural stiffness, these results demonstrate that the model can identify alternative printing designs with comparable deformation but different structural properties.

### 3.4 Solvent-Responsive 4D Deformation Behavior

The preceding experiments controlled construct deformation by varying the printing parameters. To assess whether different degrees of deformation could be achieved in a single printed construct, post-fabrication modulation was investigated. The hydrogel matrix undergoes volume changes through water loss and uptake, making solvent exchange a suitable approach [45, 46]. IPA was therefore selected to induce dehydration and shrinkage, while water was used to promote rehydration **(Fig. 5A)**. IPA-induced dehydration was able to amplify differential shrinkage between regions with different deposition densities, thereby enhancing bending. A six-layer construct with an infill distance combination of 0.8 mm/1.0 mm and a layer ratio of 1:1 (3:3) was selected for testing. Water uptake and solvent-exchange behavior were first examined to characterize the hydration response. Fully crosslinked constructs printed with the 5A5G15P bioink were lyophilized and immersed in deionized water. Rapid water absorption occurred during the first 60 minutes, and swelling equilibrium was reached at approximately 200 minutes **(Supplementary Fig. 4A)**. Alternating immersion in 99% IPA and water produced reversible mass changes within 600 s **(Supplementary Fig. 4B)**. Both mass loss in IPA and mass gain in water were faster during the initial stages than at later stages. These results demonstrate that solvent exchange can rapidly regulate the hydration state of the constructs. Following this characterization, the bending response of the selected six-layer construct was evaluated. Immersion in 99% IPA for 2 minutes induced obviously bending, while subsequent immersion in water restored the initial shape **(Fig. 5B)**. Four consecutive dehydration-rehydration cycles were then performed, each comprising 2 minutes in IPA followed by 2 minutes in water. Reversible bending and recovery were maintained throughout the four cycles. Thus, solvent exchange enabled enhanced bending and repeated shape changes without modifying the printed construct.

**Fig. 5.**
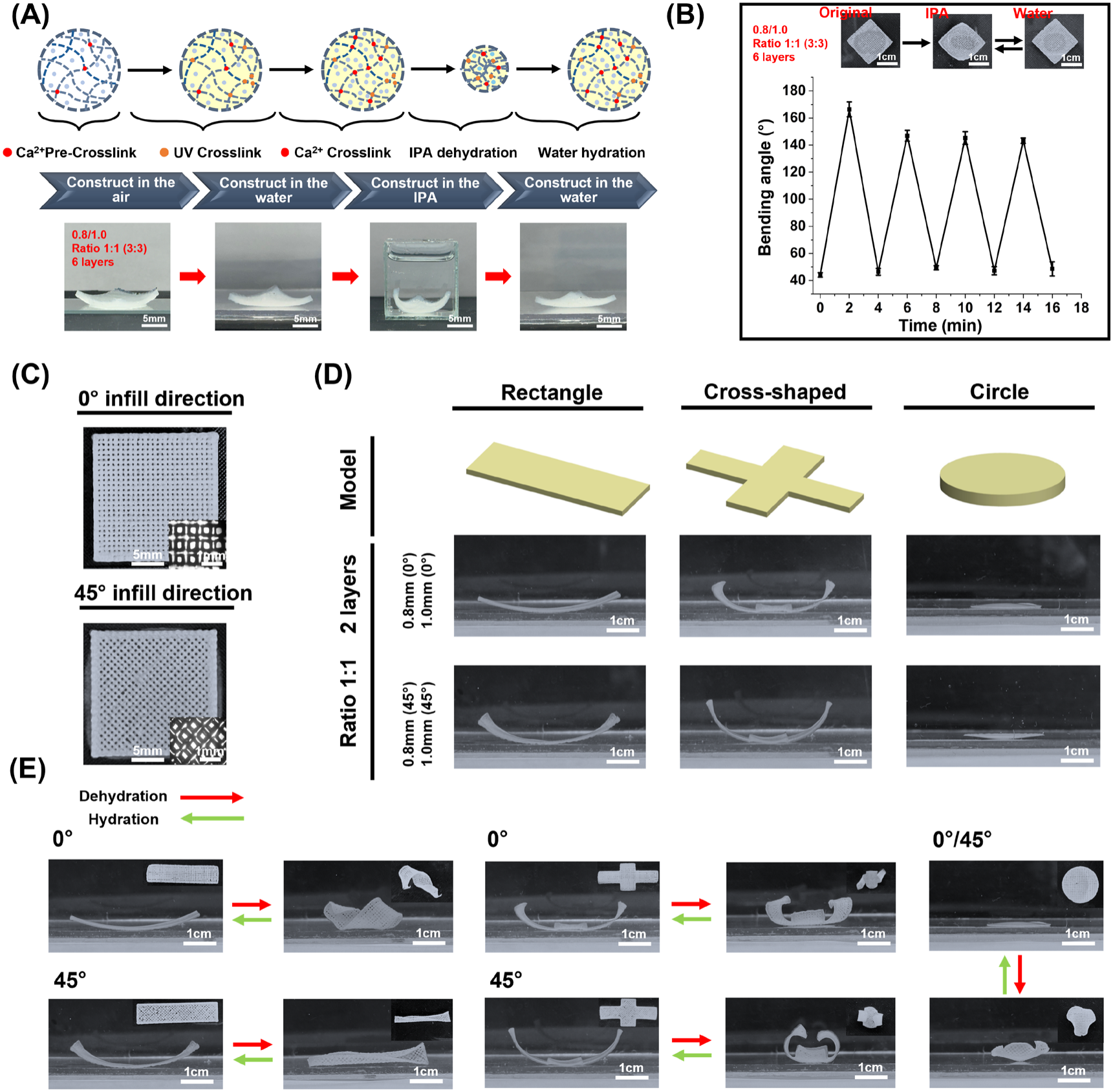
Solvent-responsive deformation and the effect of infill direction on construct deformation. **(A)** Schematic illustration of the microstructural evolution of the 0.2Ca5A5G15P bioink during crosslinking and the deformation mechanism during IPA-induced dehydration and subsequent rehydration. Representative images below show constructs printed with an infill distance combination of 0.8 mm/1.0 mm, a layer ratio of 1:1, and six total layers under air, water, and IPA dehydration/rehydration conditions. **(B)** Changes in bending amplitude over four cycles of IPA dehydration (2 minutes) and rehydration (2 minutes). The printing parameters were the same as those in **(A)**. **(C)** Macroscopic and microscopic morphologies (insets) of constructs printed with infill directions of 0° and 45°. The infill distance was 0.8 mm and the total layer number was four. **(D)** Rectangular, cross-shaped, and circular constructs printed with an infill distance combination of 0.8 mm/1.0 mm, a layer ratio of 1:1, and two total layers, together with their morphologies after crosslinking. **(E)** Deformation behavior of rectangular, cross-shaped, and circular constructs with 0° and 45° infill directions during IPA-induced dehydration and subsequent rehydration. In all photographs, the constructs are oriented such that bending occurs toward the region with the smaller infill distance.

Interestingly, bending occurred primarily along the ± 45° diagonals rather than along the x- or y-axis during these cycles. This directional response may be associated with coupled contraction of the two orthogonal fiber networks. To further examine the effects of geometry and infill direction, rectangular, circular, and cruciform constructs were designed alongside the original square geometry. Infill directions of 0° and 45° were evaluated **(Fig. 5C)**. All two-layer samples were printed with an infill distance combination of 0.8 mm/1.0 mm and a layer ratio of 1:1. After release from the substrate, no clear differences in deformation mode were observed among the tested designs **(Fig. 5D)**. Distinct deformation patterns emerged after IPA treatment **(Fig. 5E)**. Constructs with 0° infill generally bent along the diagonals. In contrast, constructs with 45° infill exhibited uniaxial or biaxial curling along the x and y directions. Circular constructs showed relatively uniform edge curling regardless of infill direction. These results indicate that solvent exchange enhances deformation, while geometry and infill direction influence the resulting deformation mode.

### 3.5 *In Vitro* Evaluation of 4D Cardiovascular Patches

The myocardium exhibits regional variations in wall thickness and a heterogeneous, anisotropic fiber architecture from the endocardium to the epicardium. The cardiac surface also has varying curvature [47, 48]. Cardiac patches for myocardial infarction (MI) treatment were therefore selected as a potential application of this 4D bioprinting strategy. A flexible biomimetic heart model was fabricated using digital light processing (DLP) photopolymerization to evaluate construct conformability **(Fig. 6A)**. Four-layer constructs with an infill distance combination of 0.8 mm/1.0 mm and a layer ratio of 1:3 were selected for this demonstration. Four-layer planar constructs with a uniform infill distance of 0.8 mm served as controls. Both groups were printed using the 0.2Ca5A5G15P bioink and measured 2 cm × 2 cm. The constructs were placed on the model surface for comparison. After deformation, the 4D constructs followed the cardiac surface curvature more closely and showed better surface contact than the planar controls. The same deformable design was subsequently used to prepare cell-seeded cardiac patches.

**Fig. 6.**
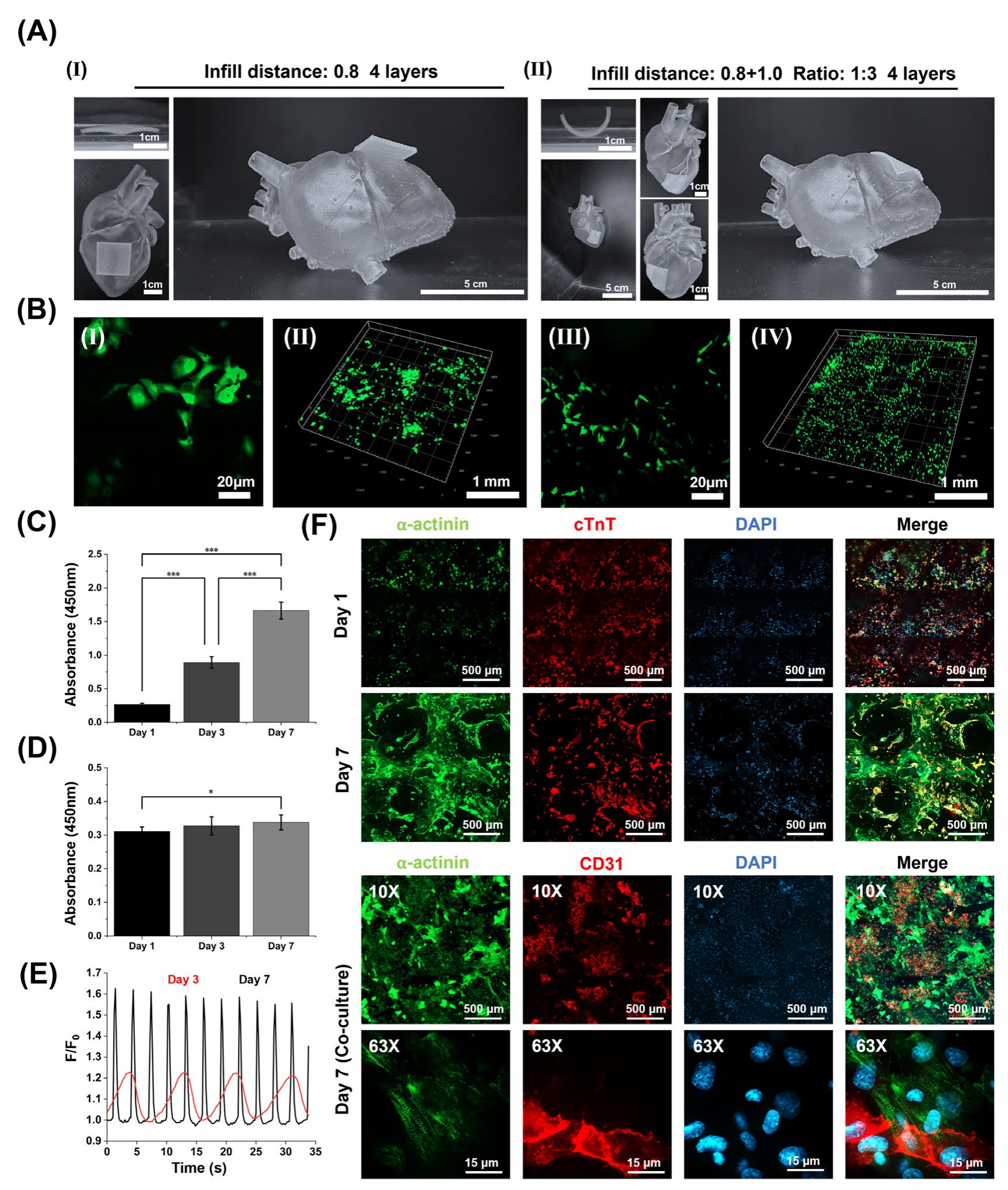
Conformability and cellular characterization of 4D cardiac patches. **(A)** Conformability on a biomimetic heart model: **(I)** a four-layer construct with a uniform infill distance of 0.8 mm; **(II)** a four-layer construct with an infill distance combination of 0.8 mm/1.0 mm and a layer ratio of 1:3. **(B)** Representative morphology of HUVECs (**I-II**) and hiPSC-CMs (**III-Ⅳ**), 3D reconstructions of their distribution on the constructs on day 3. Changes in absorbance during 7 days of culture for HUVECs **(C)** and hiPSC-CMs **(D)**. Data are presented as the mean ± SD (n = 9); ***p < 0.001 in **(C)** and *p < 0.05 in **(D)**. **(E)** Representative Ca²⁺ transient traces from hiPSC-CMs on the patches on days 3 and 7. **(F)** Immunofluorescence images of hiPSC-CMs on days 1 and 7 showing α-actinin (green) and cardiac troponin T (cTnT; red). Co-cultures of hiPSC-CMs and HUVECs after 7 days were stained for α-actinin (green) and CD31 (red). Images at 63× magnification show sarcomeric organization in hiPSC-CMs.

hiPSC-CMs were selected as the cardiomyocyte component of the cardiac patches because of their potential for myocardial repair. HUVECs were included as the vascular endothelial component. hiPSCs were cultured and differentiated into cardiomyocytes following protocols from the National Heart, Lung, and Blood Institute (NHLBI) [31]. Six wells culture plates were precoated with Matrigel to promote hiPSC adhesion. hiPSC-CMs and HUVECs were then seeded separately onto the printed constructs to evaluate cell adhesion. 3D reconstructions showed that both cell types adhered to the construct surfaces and exhibited spatial distributions corresponding to the printed structures **(Fig. 6B)**. These observations demonstrated that the constructs were cytocompatibility and could provide spatial guidance for cellular organization. To select an initial seeding ratio for subsequent co-culture, absorbance changes were compared between the two cell types over 7 days. On day 7, absorbance values for HUVECs and hiPSC-CMs reached approximately 6.5 and 1.1 times their respective day 1 values **(Fig. 6C-D)**. Based on these changes and previous culture experience, an initial seeding ratio of 3:1 (hiPSC-CMs:HUVECs) was selected for subsequent co-culture experiments. Calcium imaging and observations of contractile behavior were performed to further evaluate hiPSC-CM function on the constructs. Spontaneous contractions were observed from day 3, and the contraction frequency increased by day 7. Calcium imaging revealed clearly detectable spontaneous Ca²⁺ transients in hiPSC-CMs on the construct surface. The normalized fluorescence peaks (F/F₀) were approximately 1.23 on day 3 and 1.58 on day 7. The corresponding Ca²⁺ transient frequencies were approximately 0.1 and 0.3 Hz, respectively **(Fig. 6E)**. Together, these findings indicated increased spontaneous calcium activity and more frequent spontaneous contractions in hiPSC-CMs during culture on the constructs. Immunofluorescence staining further revealed positive signals for α-actinin and cardiac troponin T (cTnT) on day 1. However, the cells remained predominantly rounded, suggesting that they had not yet fully spread. By day 7, staining for both markers was more evident, indicating that hiPSC-CMs maintained their cardiomyocyte phenotype on the constructs. hiPSC-CMs and HUVECs were subsequently co-seeded onto the constructs at the selected ratio and maintained in co-culture for 7 days. Immunofluorescence imaging showed α-actinin-positive cardiomyocytes and CD31-positive endothelial cells distributed across the construct surfaces. Discernible sarcomeric structures were observed in the cardiomyocytes. These results supported the use of the constructs for co-culture and showed that cardiomyocytes retained sarcomeric organization under these conditions **(Fig. 6F)**.

## 4. Conclusion

This study developed a residual stress-driven 4D bioprinting strategy using spatially graded infill distances and a CaCl_2_ pre-crosslinked AGP composite hydrogel bioink. During crosslinking, construct bending was driven by effective shrinkage mismatch between regions with different deposition densities. The classical Timoshenko bilayer model provided a qualitative explanation of how total layer number and ratio influenced bending. A two-stage empirical model was further developed to predict whether observable bending would occur and to estimate the bending angle within the investigated parameter range. Using this model, infill distance combinations and layer ratios could be selected for a given target bending angle in constructs with different total layer numbers. This allowed thickness to be varied within a single bioink system, providing design options for different tissue or organ applications. Changing the infill direction produced different deformation patterns, while solvent exchange enabled reversible shape changes after printing. Cardiac patches were fabricated as an application example, with deformed constructs showing closer contact with a curved heart model than planar controls. The constructs also supported the adhesion and co-culture of hiPSC-CMs and HUVECs. Spontaneous Ca^2+^ transients and contractions were observed in hiPSC-CMs, and sarcomeric structures remained visible after co-culture. Together, this strategy provides a practical method for fabricating constructs that can be tailored to specific tissues and organs for future repair applications.

## Credit author statement

**Shuaiqi Song**: Conceptualization, Methodology, Investigation, Formal analysis, Writing-original draft, Visualization; **Tarun Agarwal**: Methodology, Writing-review & editing; **Bing Ren**: Methodology; **Shengbo Guo**: Validation; **Yongshun Lin**: Methodology, Writing-review & editing; **Jizhong Zou**: Methodology, Writing-review & editing; **Ian Hand:** Writing-review & editing; **Alice Song**: Methodology, Writing-review & editing; **Muhammad Mohiuddin:** Cardiac collaboration, Writing-review & editing; **James D. Lee**: Supervision, Writing-review & editing; **Lijie Grace Zhang**: Conceptualization, Methodology, Supervision, Funding acquisition, Writing-review & editing.

## Acknowledgment

The authors would like to thank the financial support provided by NIH award # R01HL171317, NSF AM program grant 2427645, and NIH S10OD010710. The authors also gratefully acknowledge the GWU Image Center for microscopy and image analysis and Prof. Xinran Zhang of the Institute for Soft Matter Synthesis and Metrology at Georgetown University for his kind help in rheological analysis.

