## Supplementary Data for "Programmable 4D Bioprinted Constructs with Controllable Transformations via Gradient Residual Stress Modulation"

| **Parameter** | **Value** | | |
| --- | --- | --- | --- |
| **Nozzle diameter** | 0.41 mm (22G) | | |
| **Layer height** | 0.3 mm | | |
| **Extruder temperature** | 26 ℃ | | |
| **Printing Speed** | 15 mm/s | | |
| **Infill angle** | 90° | | |
| **Infill distance** | 0.6 mm, 0.8 mm, 1.0 mm | | |
| **Infill direction** | 0°, 45° | | |
| **Air pressure** | 25-30 psi (depend on the bioinks) | | |
| **Post UV time** | **Layer number** | **Top** | **Bottom** |
|  | 2 | 2 minutes | 1 minute |
|  | 3 | 2.5 minutes | 1 minute |
|  | 4 | 3 minutes | 1 minute |
|  | 5 | 3.5 minutes | 1 minute |
|  | 6 | 4 minutes | 1 minute |
| **Post CaCl_2_ bath time** | 12 hours | | |

**Supplementary Table 1.** Optimized extrusion-based bioprinting parameters for 0.2CaAGP bioinks

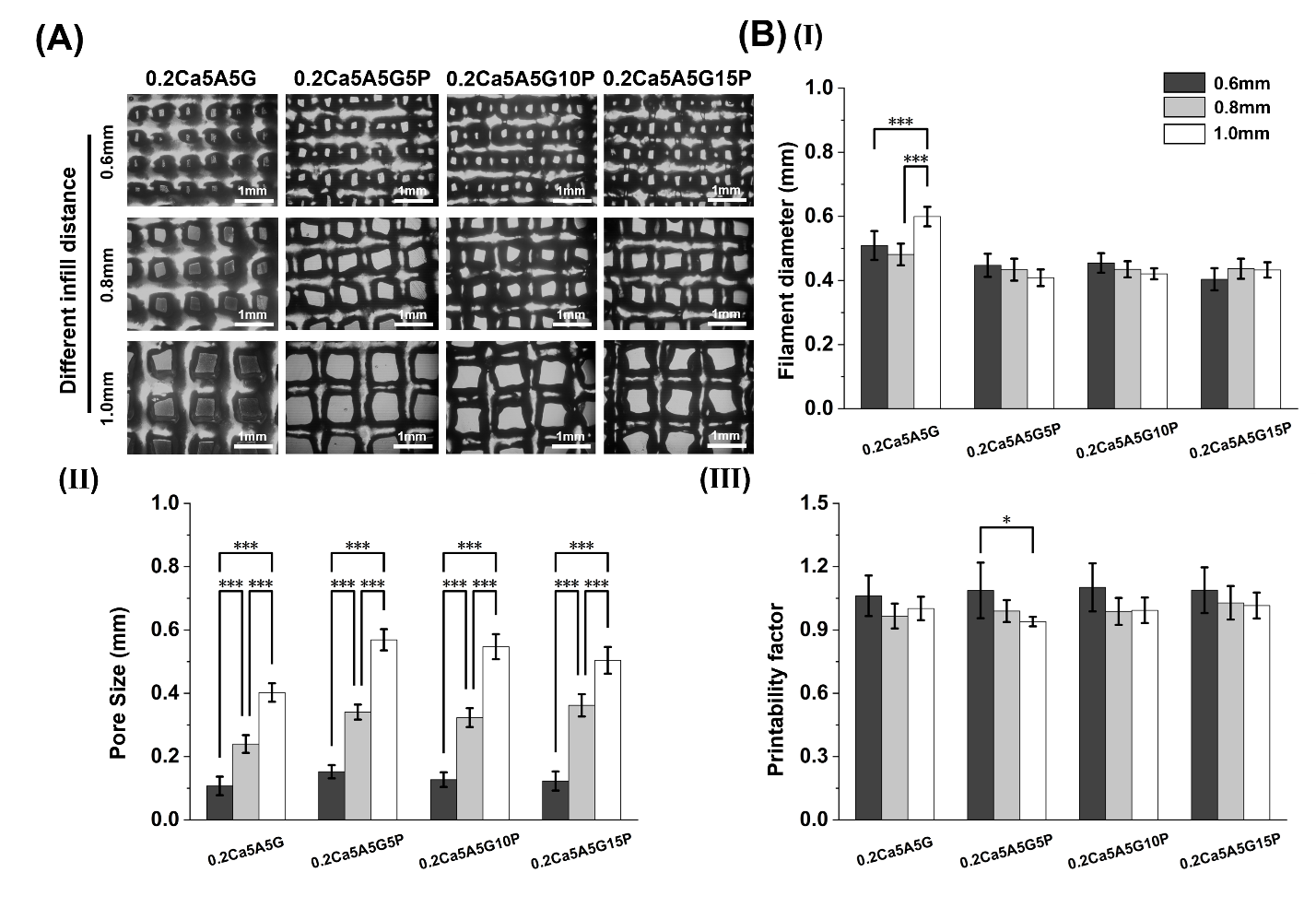

**Supplementary Fig. 1.** (A) Optical microscopy images of printed constructs with different 0.2Ca5A5G-based bioinks with varying PEGDA concentrations. (B) Quantitative assessment of printability and precision, including (Ⅰ) filament diameter, (Ⅱ) pore size, and (Ⅲ) printability factor. Data are presented as the mean ± SD, n=9, *p < 0.05 and ***p < 0.001.

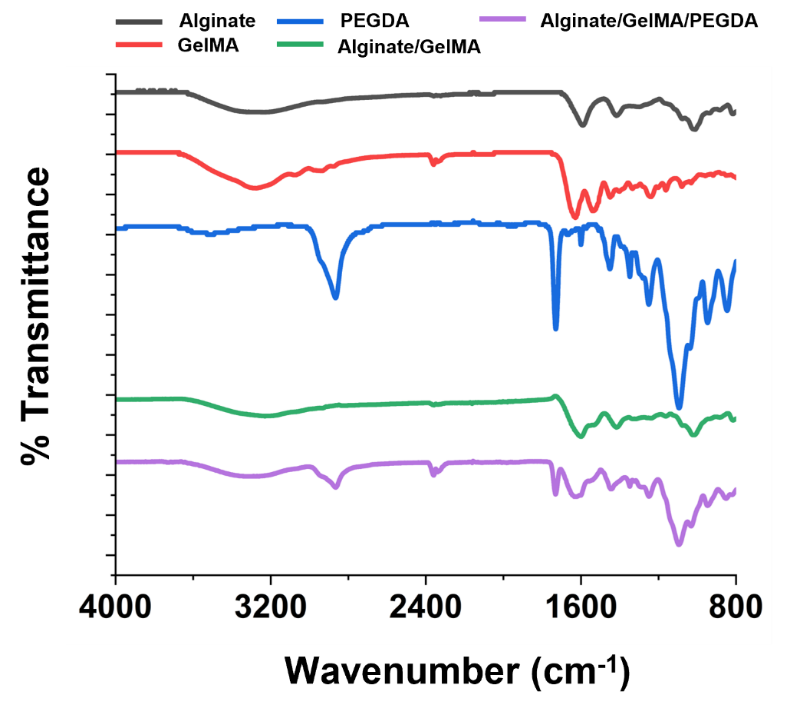

**Supplementary Fig. 2.** FTIR spectra of A, G, P, and their composite bioinks (AG and AGP) for analysis of chemical composition and functional groups.

**Supplementary Note S1. Reparameterization of the classical Timoshenko bilayer model using printing parameters**

For a bilayer consisting of two continuous, homogeneous, and perfectly bonded layers, the curvature is expressed as:

$$\begin{aligned} \theta\propto\kappa=\frac{6\Delta\varepsilon\left（ 1+m \right）^{2}}{h\left[ 3\left( 1+m \right)^{2}+\left( 1+mn \right)\left( m^{2}+\frac{1}{mn} \right) \right]}\#\left( S1 \right) \end{aligned}$$

Here, $\kappa$ is the curvature of the bilayer. $\Delta\varepsilon$ is the free strain mismatch, and $h$ is the total thickness. The parameters $m$ and $n$ are the layer-thickness ratio and effective modulus ratio, respectively. When the two layers have different free strains, interfacial constraint enforces deformation compatibility. This constraint produces a through-thickness stress distribution and an internal bending moment, causing the bilayer to bend. The printed constructs differed from the continuous bilayers assumed in the classical model. Each construct consisted of two grid regions with different infill distances, and each region could contain multiple printed layers. Consecutive layers with the same infill distance had similar effective mechanical responses. They were therefore homogenized as a single equivalent layer. Under this approximation, the grid construct was treated as an equivalent bilayer composed of dense and sparse regions.

Starting from the classical Timoshenko bilayer equation presented as Eq. (S1), the model parameters were redefined in terms of the printing variables as follows.

The difference in infill line density between the two regions was defined as:

$$\begin{aligned} \Delta\rho=\frac{1}{d_{d}}-\frac{1}{d_{s}}\#\left( S2 \right) \end{aligned}$$

Here, $d_{d}$and $d_{s}$ are the designed infill distances of the dense and sparse regions, respectively. Because infill line density is inversely related to infill distance, $\Delta\rho$ describes the deposition-density mismatch between the two regions. For the 0.8 mm/1.0 mm infill distance combination:

$$\Delta\rho=\frac{1}{0.8}-\frac{1}{1.0}=0.25 {mm}^{-1}$$

The corresponding effective free shrinkage-strain mismatch was represented as:

$$\begin{aligned} \Delta\varepsilon=\varepsilon_{d}-\varepsilon_{s}=F\left( \Delta\rho\right)\#\left( S3 \right) \end{aligned}$$

Here, $\varepsilon_{d}$ and $\varepsilon_{s}$ are the effective free shrinkage strains of the dense and sparse regions, respectively. The function $F(\Delta\rho)$ describes the relationship between infill-density mismatch and effective free shrinkage-strain mismatch. Its explicit form is not required when a fixed infill-distance combination is considered. For the 0.8 mm/1.0 mm combination, $\Delta\rho$ and $F(\Delta\rho)$ remain constant.

Let $t$ denote the thickness of one printed layer. The numbers of physical layers in the dense and sparse regions are denoted by $N_{d}$ and $N_{s}$, respectively. The total number of layers is:

$$\begin{aligned} N=N_{d}+N_{s}\#\left( S4 \right) \end{aligned}$$

The fraction of layers assigned to the dense region is defined as:

$$\begin{aligned} \varphi=\frac{N_{d}}{N_{d}+N_{s}}=\frac{N_{d}}{N}\#\left( S5 \right) \end{aligned}$$

Because all physical layers have the same thickness $t$, the equivalent thicknesses of the two regions are:

$$\begin{aligned} h_{d}=N_{d}t=\varphi Nt\#\left( S6 \right) \end{aligned}$$

$$\begin{aligned} h_{s}=N_{s}t=\left( 1-\varphi\right)Nt\#\left( S7 \right) \end{aligned}$$

The total thickness is therefore:

$$\begin{aligned} h={h_{d}+h}_{s}=Nt\#\left( S8 \right) \end{aligned}$$

The equivalent layer-thickness ratio becomes:

$$\begin{aligned} m=\frac{h_{d}}{h_{s}}=\frac{N_{d}}{N_{s}}=\frac{\varphi}{1-\varphi}\#\left( S9 \right) \end{aligned}$$

The effective modulus ratio between the dense and sparse regions is defined as:

$$\begin{aligned} n=\frac{E_{d}}{E_{s}}\#\left( S10 \right) \end{aligned}$$

Here, $E_{d}$ and $E_{s}$ are the effective Young’s moduli of the dense and sparse regions, respectively.

All constructs had the same initial length $L$ and exhibited approximately uniform bending. The bending angle could therefore be approximated as:

$$\begin{aligned} \theta\approx\kappa L\#\left( S11 \right) \end{aligned}$$

Thus, $\theta\propto\kappa$ for the relative comparison of constructs with the same initial length.

Substitution of

$$\Delta\varepsilon=F(\Delta\rho)$$

$$m=\frac{\varphi}{1-\varphi}$$

$$h=tN$$

into the classical Timoshenko equation gives:

$$\begin{aligned} \theta\propto\kappa=\frac{6nF\left( \Delta\rho\right)\varphi\left( 1-\varphi\right)}{tN\left[ n^{2}\varphi^{4}+4n\varphi^{3}\left( 1-\varphi\right)+6n\varphi^{2}\left( 1-\varphi\right)^{2}+4n\varphi\left( 1-\varphi\right)^{3}+\left( 1-\varphi\right)^{4} \right]}\#\left( S12 \right) \end{aligned}$$

This expression corresponds to Eq. (S1). For the fixed 0.8 mm/1.0 mm infill combination, $\Delta\rho$, $F(\Delta\rho)$, $t$ and $n$ remain constant. The relative bending response is therefore determined by $N$ and $\varphi$ .

All constructs had the same initial length $L$ and exhibited approximately uniform bending. The bending angle can therefore be approximated as $\theta\approx\kappa L$, giving $\theta\propto\kappa$ for constructs of equal length. For the fixed 0.8 mm/1.0 mm infill combination, $\Delta\rho$, $F(\Delta\rho)$, and $t$ remained constant. Based on the measured effective moduli, the modulus ratio $n=\frac{E_{0.8}}{E_{1.0}}$ was also treated as constant. The relative bending response was therefore determined by $N$ and $\varphi$ within this comparison.

For the 1:1, 2:2, 3:3, 1:3, and 1:5 configurations, the corresponding $(N,\varphi)$ values were:

$$\left( 2,\frac{1}{2} \right),\left( 4,\frac{1}{2} \right), \left( 6,\frac{1}{2} \right), \left( 4,\frac{1}{4} \right), (6,\frac{1}{6})$$

Using Eq. (S11), the predicted relative angles for the 1:1, 2:2, 3:3, 1:3, and 1:5 constructs were:

$$\begin{aligned} 1:0.50:0.33:0.44:0.24\#\left( S13 \right) \end{aligned}$$

The corresponding experimental average bending angles were 374.73°, 163.29°, 42.41°, 145.27°, and 49.90°, respectively. The resulting experimental ratios were:

$$\begin{aligned} 1:0.44:0.11:0.39:0.13\#\left( S14 \right) \end{aligned}$$

**Supplementary Note S2. Two-stage empirical prediction model**

A two-stage empirical model was used to predict the bending response of the printed constructs. Based on the experimentally observed bending and non-bending responses, the following screening function was used in the first stage:

$$\begin{aligned} G=\Delta\rho\left( 4d_{d}+3d_{s}+2.4\varphi-0.12N-5.8 \right)\#\left( S15 \right) \end{aligned}$$

Only the sign of $G$ was used for screening. Construct designs with $G\leq0$ were classified as non-bending and assigned a predicted angle of 0°. Designs with $G>0$ proceeded to the second-stage angle prediction. The magnitude of $G$ was not interpreted as a physical measure of deformation. For numerical calculations, the infill distances were entered in millimetres.

For construct designs with $G>0$ , the bending magnitude was described using a reduced second-order polynomial:

$$\begin{aligned} D=\beta_{0}+\beta_{1}\Delta\rho+\beta_{2}N+\beta_{3}\varphi+\beta_{4}\Delta\rho N+\beta_{5}\varphi^{2}+\beta_{6}N^{2}\#\left( S16 \right) \end{aligned}$$

Here, $\beta_{0}$ to $\beta_{6}$ are the regression coefficients, and $D$ is the preliminary prediction of the bending angle in degrees. The interaction term $\Delta\rho N$ accounts for the combined effect of deposition-density mismatch and total layer number. The quadratic terms $\varphi^{2}$ and $N^{2}$ describe the nonlinear effects of layer distribution and total layer number, respectively. This reduced form was used to represent the observed nonlinear response without including all possible second-order terms.

The regression coefficients were estimated by ordinary least-squares regression using the mean bending angles of eight construct designs that exhibited measurable bending. Each design was assigned equal weight, and the mean angles were entered to two decimal places. The four additional test designs were excluded from coefficient estimation. The resulting expression was:$\begin{aligned} D=906.2828-521.256\Delta\rho-209.622N-539.5825\varphi+80.778\Delta\rho N \\ +787.47\varphi^{2}+13.2931N^{2}\#\left( S17 \right) \end{aligned}$

The calculated values of $G$ and $D$ were combined according to the decision rule defined in Eq. (1) of the main text. The regression output $D$ was retained as the predicted bending angle only when both $G$ and $D$ were positive. Otherwise, the predicted bending angle was assigned a value of 0°.

The second-stage regression model produced an R^2^ of 0.9992 for the eight construct designs used for coefficient fitting. Four additional construct designs were subsequently evaluated without being included in the fitting process. These consisted of 1:2, 2:3, and 1:4 layer arrangements for the 0.8 mm/1.0 mm infill-distance combination and a 1:2 arrangement for the 0.6 mm/1.0 mm combination. Their bending angles were calculated using the two-stage model before experimental testing.

When the eight fitting designs and four additional test designs were pooled, the coefficient of determination between the predicted and experimental bending angles was 0.9873. This value was calculated using the 12 construct designs that exhibited measurable bending. The overall prediction error was further evaluated across all 12 construct designs that exhibited measurable bending:

$${Mean Absolute Error (MAE)}_{all}=\frac{1}{12}\sum_{i=1}^{12} \left| \hat{\theta}_{i}-\theta_{i} \right|=7.14^{\circ}$$

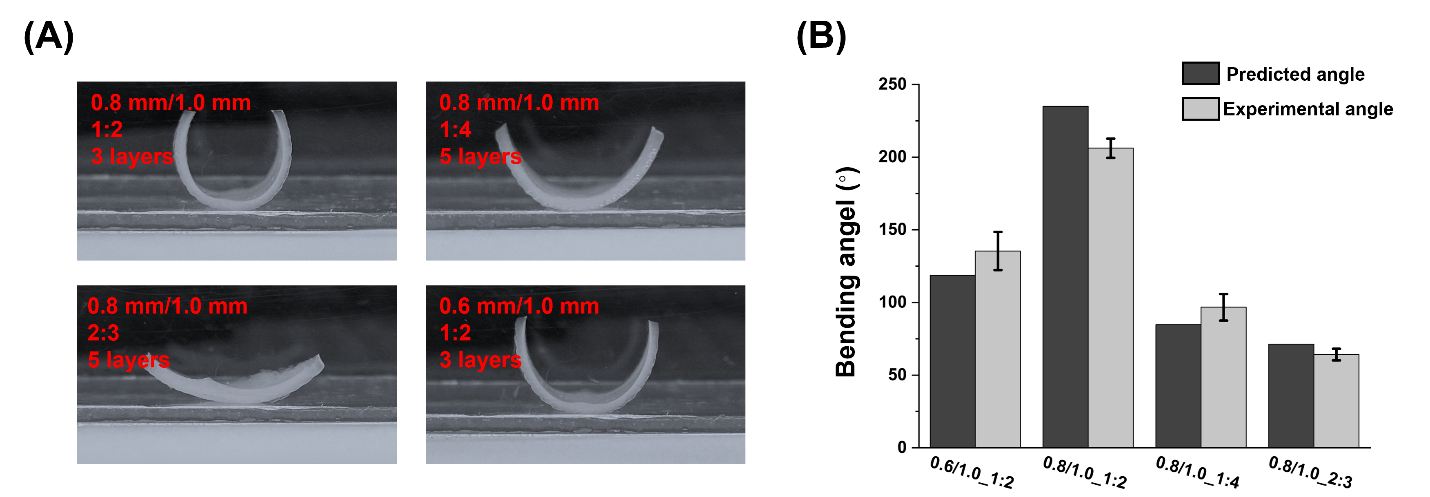

**Supplementary Fig. 3. (A) Four additional printing parameter combinations used to validate the feasibility of the two-stage empirical prediction model. (B) Comparison between the predicted and experimentally measured bending angles. Experimental data are presented as the mean ± standard deviation, n = 3; all comparisons were not statistically significant (n.s.).**

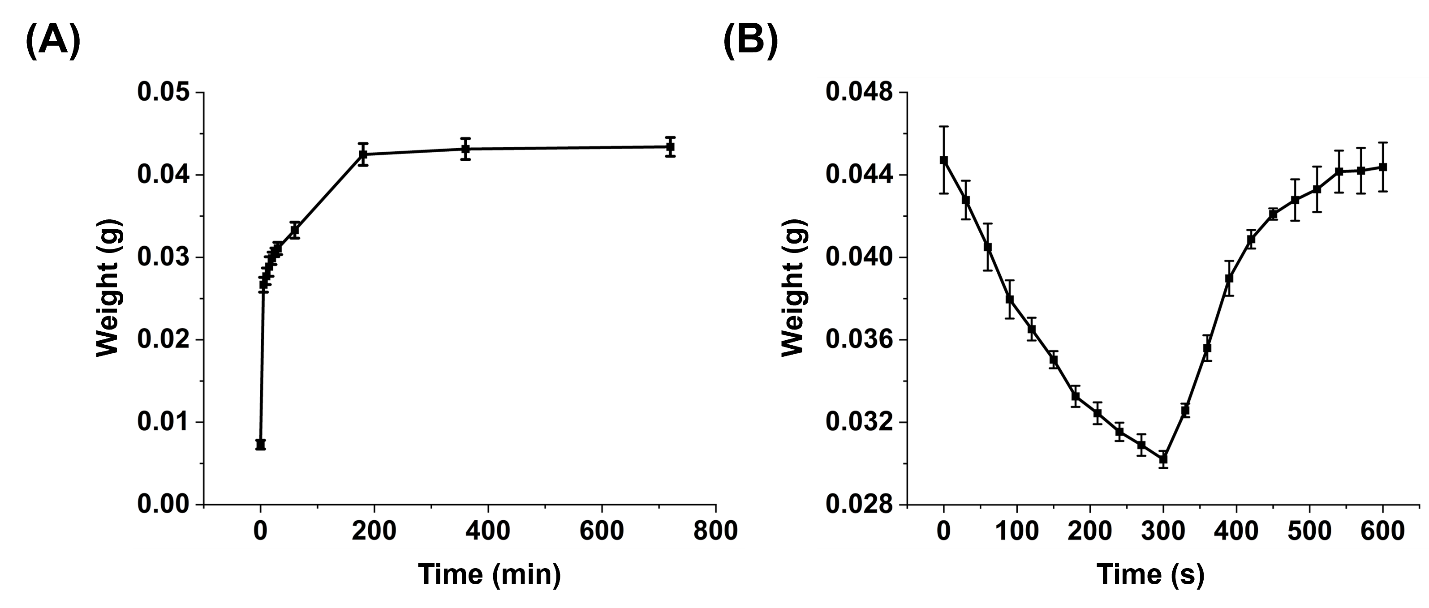

**Supplementary Fig. 4.** Weight-change behavior of fully crosslinked 0.2Ca5A5G15P bioink. **(A)** Mass change from the lyophilized state to rehydration equilibrium. **(B)** Dynamic mass changes during alternating dehydration and rehydration over 600 s. Data are presented as the mean ± SD, n = 5.
